# Two-Node Negative Feedback of ERK Signaling Facilitates Oscillatory Coding for Vertebrate Embryo Segmentation

**DOI:** 10.64898/2026.12.24.776698

**Authors:** Hamdan Raneef, Russell Beltran, Brooke Bibby, M. Fethullah Simsek

## Abstract

Sequential segmentation of vertebrate embryos is a tightly conserved process across species. Dynamics of an FGF/ERK signal gradient sourced from tail bud is central for cells to commit into segmentation. A conserved transcription factor family drives rhythmic segmentation of somites from the presomitic mesoderm (PSM) by coupling its oscillatory dynamics to FGF/ERK signal gradient via ERK phosphatases. How FGF/ERK signal axis is regulated for robust dynamics required for segmentation is unclear. We here investigated MEK-ERK-RSK axis in zebrafish embryos quantitatively at protein and gene target levels upon pharmacological and time-controlled genetic perturbations. Our results reveal RSK as a key regulator of FGF/ERK signal in the PSM as well as neighboring neural and notochord tissues. We further reveal the ERK pathway acts through two-node negative feedback circuit in vertebrate embryo tail and perturbing either ERK or RSK nodes drives the system into oscillatory behaviour. The segmentation clock may exploit that oscillatory tendency of the pathway by coupling to ERK directly. Intriguingly, ERK dimerization and its cytoplasmic retention informs somite sizes despite no change observed in ERK activity gradient peak. Challenging classical wavefront model, those results point to a non-transcriptional role of cytoplasmic ERK for vertebrate segmentation.

## INTRODUCTION

### Sequential segmentation of vertebrate embryos

Multicellular embryos organize into functionalized tissue structures in a highly reproducible fashion. Despite the rigidity of developmental programme, positioning, repetition, and form of those structures are flexible to evolve novelties [1]. Somite segmentation in vertebrates is a display for such robust and evolvable patterning [2, 3]. The middle germ layer, mesoderm, sequentially segment into species-specific counts and sizes of somites along the major embryo axis. Head-to-tail repetitive somite pairs bilaterally flank the embryonic midline structures [4]. The unsegmented tail (presomitic) mesoderm (PSM) cells express an oscillatory molecular clock, hairy-enhancer split-related (Her/Hes) transcription factors. Clock oscillations travel through the tissue from tailbud towards somites as synchronized cells paddle the dragon boats of future somites [5–7]. Out of several Her/Hes clock ticks they experience (2 – 7 times during zebrafish somitogenesis), tail mesoderm cells commit to make somites only once [8, 9]. This is due to the clock’s coupling to the tail-sourced signal gradients. The fibroblast growth factor (FGF) gradient is established from tailbud towards somites [10–12]. Mesodermal progenitors stop transcribing *Fgf* mRNA soon after joining the tailbud; resulting in a declining amount of *Fgf* transcripts over time [13]. As new cells join and extend the tail mesoderm in the posterior, and new somites bud off from the tissue in the anterior, an exponentially decreasing *Fgf* mRNA gradient establishes along the PSM. Translated and secreted FGF ligands diffuse and bind to FGF receptors to activate downstream kinase cascade to ERK, further dispersing the spatial gradient span [14, 15].

Notably, FGF/ERK signal cascade (from FGFR to activated Ras, Raf, MEK and ERK) wires with bottom-up feedback loops [16] (**Figure 1a**) resulting in a sigmoidal-shaped ERK gradient [17]. Stabilizing both the feedback (Dusp6 in zebrafish) and non-feedback (Dusp4 in zebrafish) phosphatases of ERK, the Her/Hes clock swiftly pushes the ERK activity down [18]. This gives rise to “clock-driven oscillatory gradient” (COG) dynamics flip-flopping between shallow low-amplitude and steep high-amplitude modes [19, 20]. Clock mutant embryos which lack these dynamics fail to segment somites [21–24]. Zebrafish clock mutants can be reconstituted to make somites at will, by merely driving those oscillatory gradient dynamics with pharmaceutical pulses [19]. As a well-conserved and robust patterning process, ERK activity must be tightly regulated in somitogenesis. Both upstream FGF gradients and clock oscillations influence ERK activity dynamics for segmentation, and the robustness of ERK activity may be shaped through feedback mechanisms along the FGF/ERK pathway (**Figure 1a**). Refined chemical approaches aimed at deconvoluting different nodes within the FGF/ERK pathway can highlight molecular underpinnings of the segmentation process.

**Figure 1.**
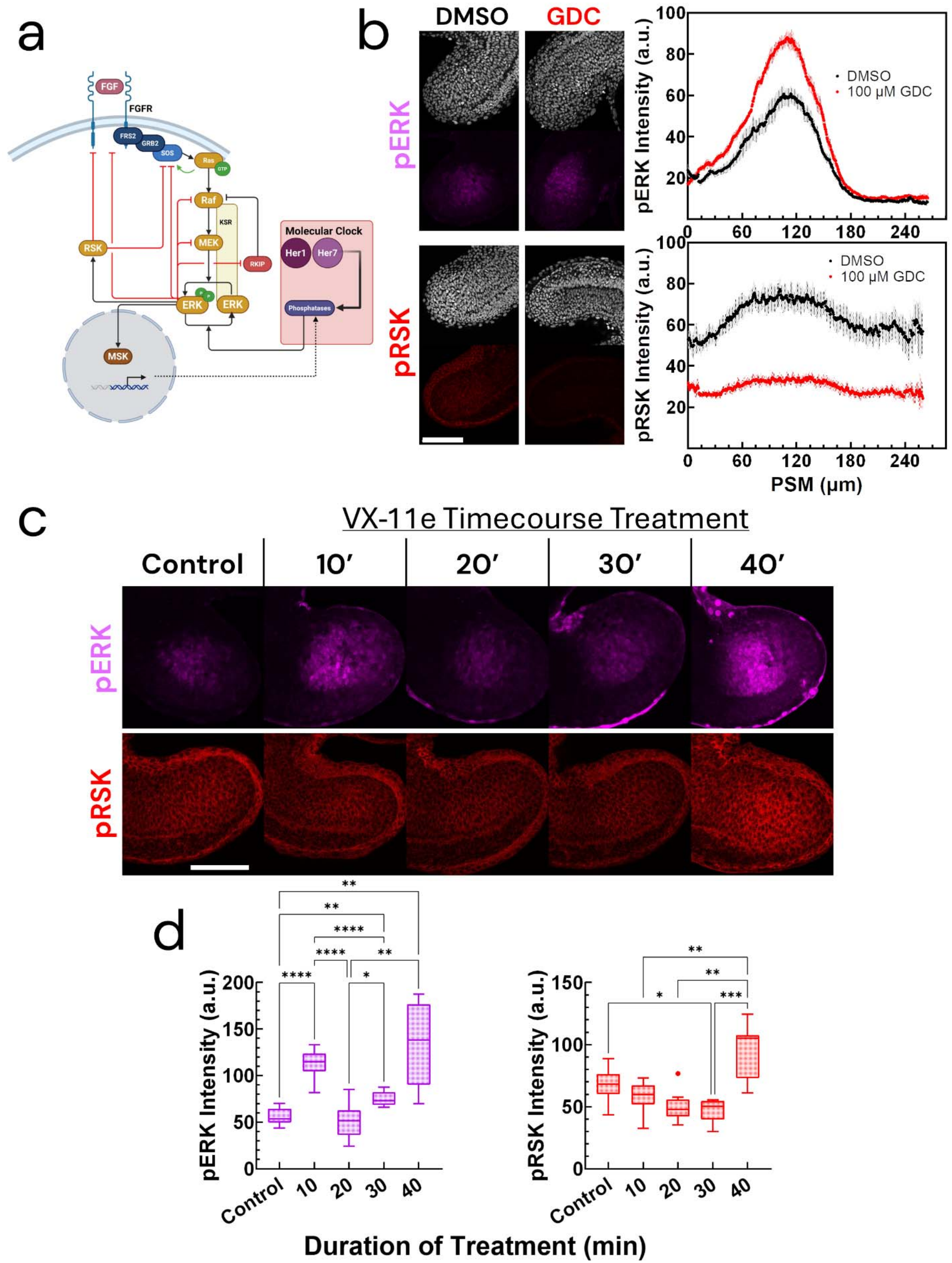
**(a)** Schematic summary of FGF-ERK pathway and its coupling to the molecular segmentation clock (pink box) in the vertebrate embryo. Her/Hes family transcriptional factors run the segmentation clock across species, where Her1 and Her7 are key clock components in zebrafish. Known negative feedback from ERK and RSK nodes are highlighted with red colour. **(b) (left)** Representative pERK (top, magenta) and pRSK (bottom, red) immunostaining images in 18 somite stage zebrafish embryo tail after 100 µM Ravoxertinib (GDC) treatment for 40 min (right) or DMSO (left). Cell nuclei counterstain is shown in grayscale. Posterior is left. **(right)** Spatial profile quantification of pERK (top) and pRSK (bottom) along the PSM for DMSO (black, n=8) vs. GDC (red, n=9) treated embryos. **(c)** Sample images of pERK (top, magenta) and pRSK (bottom, red) immunostaining upon different durations (0 – 40 min) of VX-11e inhibition. All embryos are fixed at 18 somite stage at the end of drug treatment. Posterior is right. **(d)** Peak intensities of pERK (n=8, 10, 10, 9, and 8 resp. for control, 10, 20, 30, and 40 min treatments) and pRSK (n=8, 9, 8, 10, and 9 resp.) for VX-11e ERK inhibition experiments. In pERK, p<0.0001 for 10 min vs. ctrl, 20, and 30 min, =0.0034 (ctrl vs. 30 min), 0.0095 (ctrl vs. 40 min), 0.9889 (ctrl vs. 20 min), 0.0184 (20 vs. 30 min), and 0.0059 (20 vs. 40 min). In pRSK, p=0.0319 (ctrl vs. 30 min), 0.0049 for 10, 0.0012 for 20, 0.0008 for 30 vs. 40 min. Spatial profiles are presented as mean±s.e.m. Box and whisker plots are 10^th^ – 90^th^ percentile with outliers shown as dots. Microscopy images are lateral view. Scale bars are 100 µm.

### Feedback regulations in ERK pathway

Feedback loops maintain robust response patterns and the oscillatory characteristics of ERK response *in vitro* [25]. Strong negative feedback (NF) from ERK to Raf confers robustness of the FGF-ERK signalling pathway loopsSoscilal phosphorylate and inhibit the upstream adaptor protein SOS, disrupting its association with GRB2 [27]. ERK-mediated phosphorylation further inhibits signalling at the receptor level (FGFR), shutting down the FGF-ERK pathway upon excessive activation of the FGFR [28]. Additionally, inhibitory phosphorylation of MEK1 on the T292 residue is regulated by ERK1/2 activity *in vitro* [29, 30]. Thus, formation of the MEK1/2 heterodimer is negatively regulated by ERK-mediated phosphorylation of MEK1 on T292, a residue missing on MEK2. Beyond ERK-regulated feedback loops, a wider negative feedback loop is identified between RSK2, a kinase target of pERK, and membrane level proteins, FGFR1 and SOS [31, 32]. While positive feedback (PF) loops are comparatively sparse, a well-characterized one arises at membrane level in Ras activation by SOS (**Figure 1a**). Ras-GTP mediated relief of SOS autoinhibition leads to sustained activation of Ras [33]. An *in vitro* study further identified ERK-mediated phosphorylation of Raf kinase inhibitor protein (RKIP) which relieves Raf from RKIP and fortifies downstream signalling. As RKIP is phosphorylated by other kinases, it is yet unclear how central that PF is for ERK axis regulation [25]. Most of the characterized feedback loops are regulated through inhibitory phosphorylation by ERK or its kinase targets [30] (**Figure 1a**). However, transcriptional induction of inhibitors, *e.g.*, Dusp, Sprouty, and Sef, is also a major NF mechanism within the FGF/ERK pathway [34].

Feedback and feed-forward motifs in signal systems enable cells to carry out regulative responses: while NF strength can either create damped oscillations or stabilize signal readout (homeostasis), PF can reinforce the input leading to all-or-none outcomes (hypersensitivity) [35]. Delayed NF may lead to stable oscillatory responses whereas reciprocal (double) negative regulation may create a toggle-switch response [36]. Likewise, coherent feed-forward motifs help with noise reduction and incoherent feedforward motifs enable perfect adaptation following signal transients [37, 38]. Earlier *in vitro* studies pointed to distinct ERK response dynamics between epidermal, fibroblast, and neural growth factors [39, 40]. Later literature on FGF/ERK axis alone realized cells can respond in adaptive, oscillatory, or persistent fashion respectively for transient, low, or high input activation [41].

To sum, FGF/ERK signaling has been studied extensively *in vitro* and shown to involve both negative and positive feedback mechanisms that carry out regulative responses. However, it has been challenging to understand how the *in vivo* systems combining multiple feedback loops at play ensure robustness. Role of these feedback loops in shaping ERK activity dynamics during vertebrate embryogenesis have yet to be elucidated. Zebrafish embryos enabling multiplexed data acquisition upon precise perturbations are ideally suited to examine these feedback loops in an organismal context. FGF/ERK signaling goes wrong in many diseases, so understanding how pathway dynamics are controlled in a complex system is essential.

## RESULTS

### Two separate negative feedback nodes regulate ERK dynamics in zebrafish PSM

To resolve the feedback dynamics within the FGF/ERK pathway instructing somitogenesis, we sought to quantify protein activity with whole-mount fluorescent immunohistochemistry (IHC) in its native context following controlled signal perturbations in zebrafish embryos. Having established IHC protocols (see **Supplementary Methods**, **Figure S1**), we first targeted the NF loop nodes, ERK and RSK to quantitate feedback dynamics.

For ERK, we focused on drugs directly inhibiting ERK kinase activity with high specificity, instead of drugs preventing phosphorylation of ERK by upstream kinase, MEK. We used two ATP-competitive drugs with different inhibitory strengths reported *in vitro*: Ravoxertinib (GDC-0994) [42], and VX-11e [43]. We hypothesized that preventing the negative feedback loops downstream ERK node would result in an increase in pERK, however, kinase targets of ERK should diminish. When we treated 16 somites-stage embryos with either 100 µM GDC-0994 (GDC) or 20 µM VX-11e for 40 min, we indeed observed an increase in pERK levels upon ERK kinase activity block (**Figure 1b,c**). As hypothesized, the pRSK gradient diminished in GDC-treated embryos in comparison to DMSO-treated controls (**Figure 1b**). However, in VX-11e treated embryos we observed an increase in pRSK; prompting us to carry out a time course experiment with varying durations from 10 to 40 min (**Figure 1c**). As such, we observed that the pRSK levels gradually decreased upon VX-11e exposure for the first 20 min as anticipated, reaching a low plateau. Upon relaxation of the negative feedback, pERK showed an immediate increase within 10 min. After 20 min, the pERK returned to its initial level, and with further sustained low levels of pRSK, pERK increased again until 40 min. We observed a sudden raise of pRSK levels from 30 to 40 min of the treatment overshooting the initial state, which indicates stronger than control level of pERK after 20 min overcame drug inhibition (**Figure 1d**). In summary, pERK levels exhibited adaptive response to direct and mild inhibition of ERK kinase activity for short durations; and the dynamics overshot the initial steady state for both pERK and pRSK under persistent inhibition.

Dynamics showing robustness to short-term changes but also plasticity or reprogramming in response to long-term inhibition is a signature of non-linear response in the NF architecture. We hypothesized this non-linearity may come from multiple negative feedback nodes working at varying timescales and strengths. Given that pRSK is a known negative regulator of ERK activity, we sought to determine whether this potential NF loop influences ERK dynamics in the PSM. To test, we inhibited RSK with 50 µM BI-D1870, an ATP-competitive inhibitor [44], for 30 min. RSK inhibition caused several notable changes in ERK activity (**Figure 2a**). There was a drastic increase in pERK levels in the PSM (**Figure 2a**). We further observed ERK activity in tissues where it is normally low or absent, such as the notochord and neural tube. Additionally, there was increased nuclear localization compared to control embryos and the pERK gradient in the PSM shifted posteriorly (**Figure 2a,b**).

**Figure 2.**
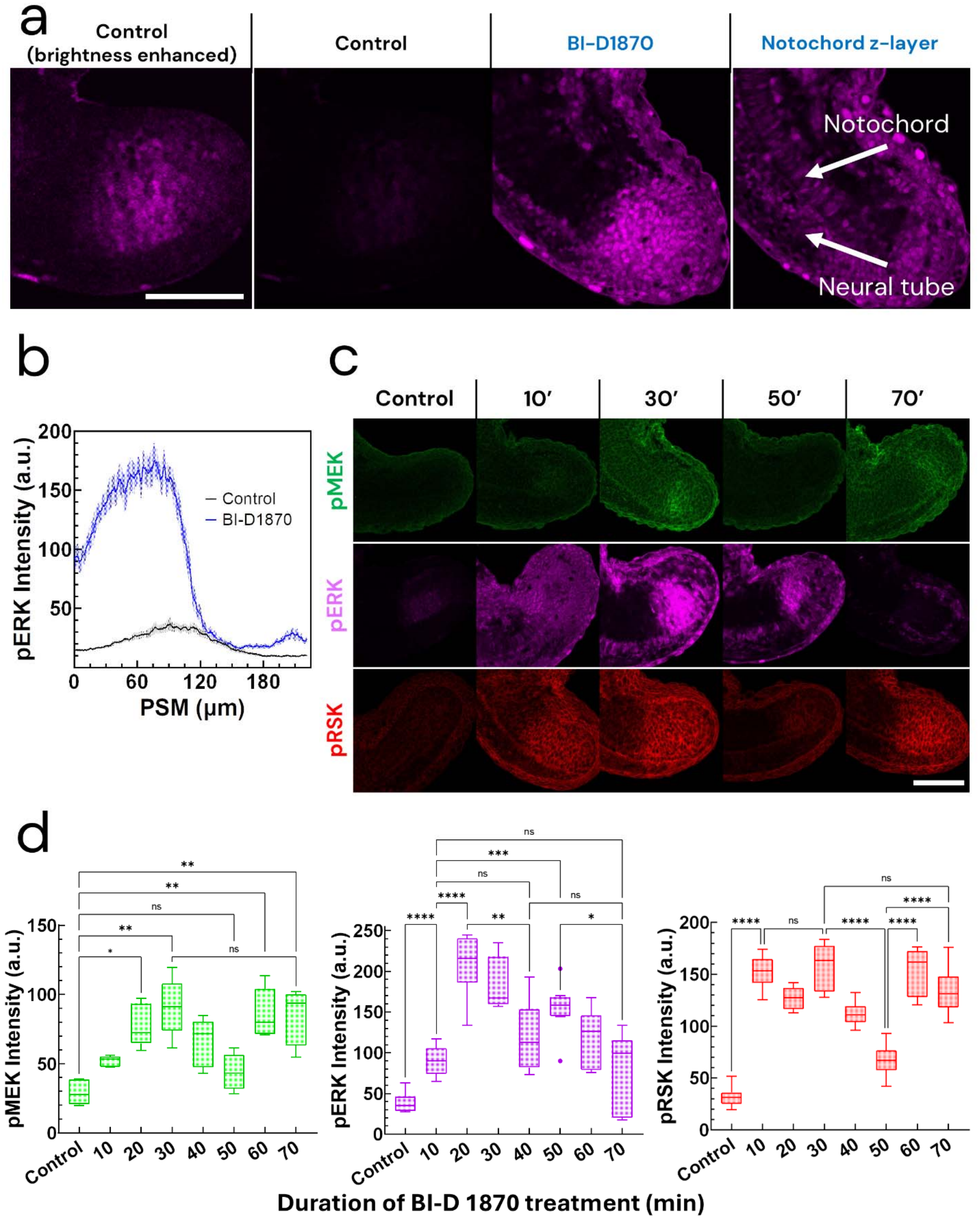
**(a)** Representative pERK immunostaining (magenta) images of DMSO (2^nd^ from left) vs. BI-D1870 treated (50 µM, 40 min, 3^rd^ from left) embryos fixed at 18 somite stage at the end of treatment. Control image is brightness-enhanced to show the gradient (1^st^ from left). Projection from a confocal z-section corresponding to the notochord layer is shown (4^th^ from left). **(b)** Spatial profile of pERK along the PSM for DMSO (black, n=10) vs. BI-D1870 (blue, n=9) treated embryos. **(c)** Sample images of pMEK (top, green), pERK (middle, magenta), and pRSK (bottom, red) immunostaining upon different durations (0 – 70 min) of BI-D1870 inhibition. Embryos are fixed at 18 somite stage at the end of drug treatment. **(d)** Peak intensities of pMEK (green, n=7, 5, 5, 5, 5, 5, 5 and 5 resp. for control, 10, 20, 30, 40, 50, 60 and 70 min treatments), pERK (magenta, n=9, 10, 9, 9, 8, 10, 13 and 10 resp.), and pRSK (red, n=9, 10, 9, 10, 10, 9, 8 and 9 resp.) for BI-D1870 RSK inhibition experiments. In pMEK, p=0.0293 for ctrl vs. 20 min, 0.0022 (30 min), >0.9999 (50 min), 0.0055 (60 min), and 0.0062 (70 min) and >0.9999 for 30 vs. 70 min. In pERK, p<0.0001 for 10 min vs. ctrl, and vs. 20 min, >0.9999 (10 vs. 70 min), = 0.0007 (10 vs. 50 min), 0.0087 (20 vs. 40 min), 0.7979 (40 vs. 70 min), and 0.0140 (50 vs. 70 min). For pRSK, p<0.0001 for 50 vs. 30, 60, and 70 min and ctrl vs. 10 min, 0.4258 (30 vs. 70 min), and >0.9999 (10 vs. 30 min). Spatial profiles are presented as mean±s.e.m. Box and whisker plots are 10^th^ – 90^th^ percentile with outliers as dots. Microscopy images are lateral view. Posterior is right. Scale bars are 100 µm.

To gain a comprehensive understanding of how signaling dynamics change following RSK inhibition, we performed a time-course experiment with BI-D1870. Levels of active MEK, ERK, and RSK were quantified at 10-min intervals up to 70 min treatment (**Figure 2c**). Activities of all three molecules showed an oscillatory trend throughout the treatment with peak-to-peak intervals ∼35 min (**Figure 2d**). For pRSK, we observed an increasing trend until 20-30 min, decreasing by 50 min, and rising back by 60 min. Peaks of pMEK oscillations led pRSK by ∼5-10 min, and pERK peaks lagged behind by ∼5-10 min. Dynamic changes in pERK localization were also observed during the time-course. In the control, pERK localized to both the cytoplasm and nucleus.

Within the first 10 min of pRSK inhibition, pERK became predominantly nuclear. Between 30 and 50 min, it shifted toward a more cytoplasmic distribution, and after 60 min, returned to a nuclear distribution (**Figure 2d**). Lastly, ectopic pERK activity in the notochord and neural tube was evident from 10 to 50 min into the treatment but was no longer observed beyond 50 min; indicating a slower acting, possibly transcriptional, feedback response to ectopic ERK activity in those tissues.

Overall, these experiments showed that ERK activity is prone to oscillations with ∼35 min period in zebrafish PSM (**Figures 1d and 2d**), notably close to segmentation clock period. This oscillatory tendency is supressed by pRSK NF node. Inhibitory disruption of either ERK or RSK nodes can put the system into oscillatory state; transient for ERK inhibition and more persistent for RSK inhibition.

### The segmentation clock’s coupling to ERK can induce non-linear response

The segmentation (Her/Hes) clock physically interacts with and stabilizes Dusp4 and Dusp6 phosphatases of ERK, leading to instructive ERK oscillations for somite segmentation [18]. We reasoned the Her – Dusp – pERK coupling may be exploiting this suppressed oscillatory tendency of MEK-ERK-RSK axis. As such, we anticipated overexpression of Her clock in zebrafish would decouple negative feedback from ERK to its upstream kinase MEK (**Figure 3a**). We had previously shown that heat shock promoter driven Her overexpression results in reduction in pERK at 10- and 30-min time points and near complete elimination of ERK activity by 60 min [19]. When we quantified pMEK upon clock overexpression, we observed an immediate increase by 10 and 20 min and a declining trend onwards (**Figure 3b**). These results prompted us to check pERK dynamics in a finer time resolution as well. We interestingly observed a resurgence of pERK activity at 20 min, after going back to decline trend with sustained clock overexpression (**Figure 3c**). Overall, our findings support the hypothesis that two NF nodes (ERK and RSK) work at varying time scales and clock expression decouples the ERK and MEK activity as it drives pERK oscillations.

**Figure 3.**
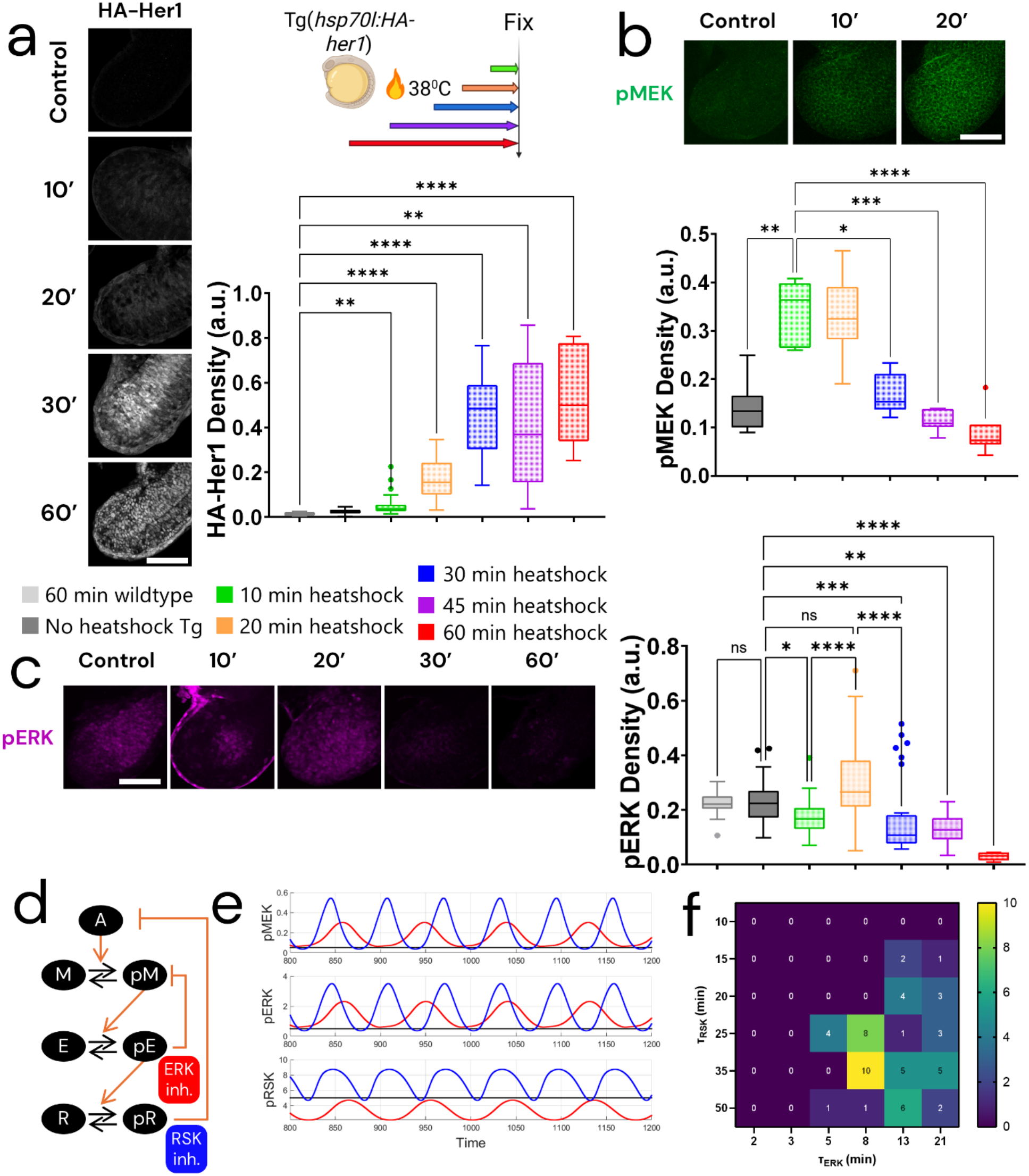
**(a)** Representative HA-Her1 immunostaining (gray, left) images for various duration (0 (dark grey), 10 (green), 20 (orange), 30 (blue), 45 (purple), or 60 (red) min) of heatshock induction at 38°C (top). Normalized HA-Her1 density over the course of heatshock induced overexpression of HA-Her1 proteins (n= 36, 22, 19, 13, 11, and 11 for 0, 10, 20, 30, 45, and 60 min heatshock durations resp., right). Wildtype embryos did not display any ectopic HA-immunostain upon the longest duration of heatshock (light grey, n=5). p= 0.1497, 0.0073, <0.0001, <0.0001, 0.0046, and <0.0001 for wildtype heatshock vs. 0, 10, 20, 30, 45, and 60 min Tg heatshock resp. **(b)** Representative pMEK immunostaining (green) images for 10 and 20 min heatshock as well as no heatshock controls (top). Normalized pMEK peak density over the course of heatshock induced overexpression of HA-Her1 proteins (n= 9, 6, 9, 9, 7, and 7 resp., bottom). p=0.0024, 0.9204, 0.0285, 0.0005, and <0.0001 for 10 min vs.0, 20, 30, 45, and 60 min heatshock resp. **(c)** Representative pERK immunostaining (magenta) images for 10, 20, 30, and 60 min heatshock as well as no heatshock controls (left). Normalized pERK peak density over the course of heatshock induced overexpression of HA-Her1 proteins (n= 14, 33, 39, 34, 28, 9 and 8 resp., right). p=0.1655 (60 min WT vs. Tg No heatshock), 0.0169 (0 vs. 10 min), <0.0001 (10 vs. 20 min), 0.1461 (0 vs. 20 min), <0.0001 (20 vs. 30 min), 0.0007 (0 vs. 30 min), 0.0046 (0 vs. 45 min), <0.0001 (0 vs. 60 min). **(d)** A minimalistic *in silico* model of two-timescale double negative feedback network. An activator A phosphorylates MEK (M), which phosphorylates ERK (E), which then phosphorylates RSK (R). E in turn inhibits M activity quickly and R inhibits upstream A activity slowly. Inhibitory drugs for E (red) and R (blue) are modeled alongside baseline steady state levels without treatment (black). **(e)** pMEK-pERK-pRSK axis become oscillatory upon either ERK (red) or RSK (blue) inhibition in simulations. **(f)** Heatmap of successful parameter sets with emergent oscillatory dynamics after perturbation, for RSK (τ_RSK_) vs. ERK (τ_ERK_) time delay parameters tested. Box and whisker plots are 10^th^ – 90^th^ percentile with outliers as dots. Microscopy images are lateral view. Posterior is left. Scale bars are 100 µm.

### A two-timescale feedback architecture can explain oscillatory network behaviour

A typical negative feedback (NF) system converges smoothly to a stable steady state. Delayed NF can destabilize the system when its strength is increased. This will first result in dampened oscillations and a further increase in strength can push the system into Hopf bifurcation to exhibit sustained limit cycle oscillations. We here observed MEK-ERK-RSK cascade displaying an opposite trend where the system functions under strong repressive pRSK feedback at its steady state and weakening either pERK or pRSK NF node invokes oscillatory behaviour in pERK. Such behavior can be explainable with feedback competition, upstream buffering molecules, nonlinear phosphatase regulation, or distinct fast and slow feedback branches. We built an *in silico* single-cell model to interpret the dynamics data obtained from developing embryos (**Figure 3d**). A minimalistic model assumed two-timescale feedback involving ERK and RSK nodes. A total of 56 parameter sets out of 18,108 tested, where integral feedback accumulates slowly with respect to ERK dynamics, were able to explain key oscillatory dynamics arising in perturbation experiments (**Figure 3e**). Successful oscillations were obtained when NF delays for each node exceed a minimum duration and act at varying timescales (5-21 min for ERK vs. 15-50 min for RSK, **Figure 3f**).

### Sub-cellular localization of ERK activity alters segmentation phenotype

Evidence for how cells interpret pERK oscillations as they commit to segment somites is lacking. Furthermore, as pERK localizes to both the cytoplasm and the nucleus in the PSM, it is unclear whether cytoplasmic pERK has potential post-translational roles in somite commitment. Both ERK and RSK inhibitors tested had changed pERK levels as well as its subcellular localization dynamics. Moreover, deciphering the segmentation phenotypic impact of drugs creating tissue-wide pERK oscillations alongside endogenous Her clock activity is tricky.

Notably, ERK dimerization plays a key role in cytoplasmic anchoring of stimulated ERK [45]. Hence, we treated embryos with a dimerization-specific inhibitor of ERK, DEL-22379 [46]. DEL-22379 is reported *in vitro* not to alter pERK activity but prevent ERK dimerization [46]. DEL-22379 was initially trialed at 50–100 μM to ensure effective block of dimerization, but these concentrations caused near-complete embryo lethality. Hence, we proceeded with a lower dose of 20 μM which resulted in <10% mortality in all trials. We indeed observed no significant change in pERK gradient upon DEL-22379 treatment (**Figure 4a,b**). However, pERK was significantly more localized to the nucleus upon 35 minutes treatment (**Figure 4c**). We further quantified the impact of DEL-22379 on transcriptional regulation of ERK pathway targets, performing fluorescent *in situ* hybridization (FISH) for *dusp6*, an early response gene target of the pathway (**Figure 4d**). We did not observe a significant change in *dusp6* peak expression although gradient shape slightly changed (**Figure 4d,e**). Overall, we identified a pharmacological intervention where neither pERK nor its downstream activity is altered but cytoplasmic retention of pERK is impaired (DEL 22739).

**Figure 4.**
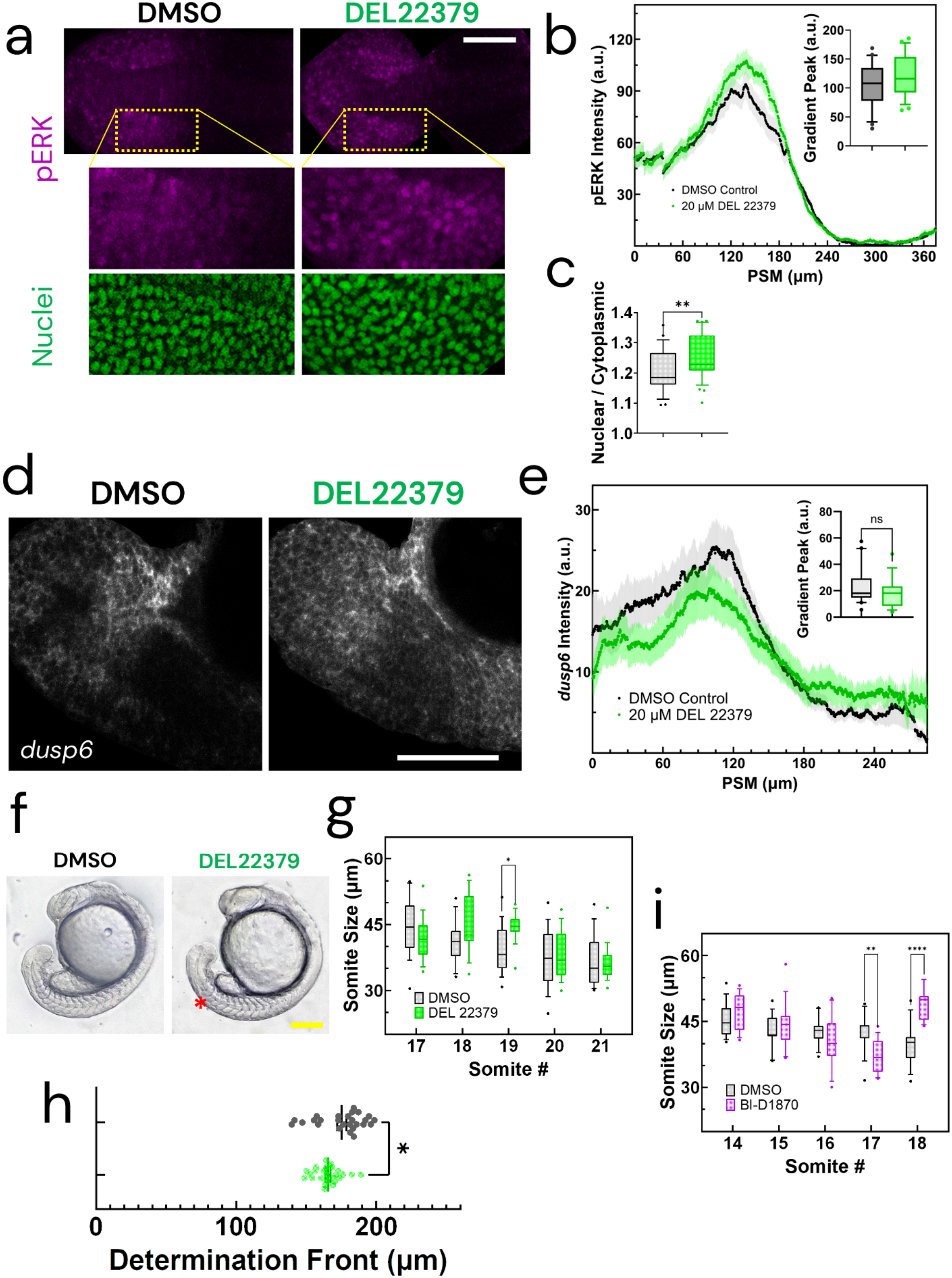
**(a)** Representative pERK immunostaining (magenta) images for DEL-22379 (20 µM, 35 min, right), or DMSO (left) treated embryos fixed at 12 somite stage at the end of the treatment. Dorsoventral view of flat mounted tissues from stitched confocal sections are shown (top), alongside magnified region for pERK (magenta) vs. nuclear (green) signal (bottom). Scale bar is 100 µm. **(b)** Spatial profile of pERK gradient along the PSM for DMSO (black, n=26) or DEL-22379 (green, n=26) treated groups. Peak intensities are compared in inset. p=0.2510. **(c)** Nuclear vs. cytoplasmic localization of pERK in DEL-22379 (green) or DMSO (black) treated embryos. p=0.0095. **(d)** Representative *dusp6* RNA expression (tyramide amplified fluorescent *in situ* hybridisation) (grey) images for DEL-22379 (20 µM, 1 hour, right) or DMSO (left) treated embryos fixed at 17 somite stage at the end of the treatment. Lateral view. Scale bar is 100 µm. **(e)** Spatial profile of *dusp6* RNA gradient along the PSM for DMSO (black, n=20) or DEL-22379 (green, n=18) treated groups. Peak intensities are compared in inset. p=0.2159. **(f)** Sample brightfield images of 21 somite stage zebrafish embryos observed for somite sizes following DMSO (left) or DEL-22379 (20 µM, 35 min, right) treatments at 14 somite stage. Somites with altered sizes are highlighted with red asterisk. Yellow scale bar is 200 µm. **(g)** A-P somite sizes for DMSO (black, n=17) or DEL-22379 (green, n=18) treated groups. p=0.0118 for 19^th^ somite comparison, >0.05 for the rest. **(h)** The determination front position as calculated from 22% critical SFC of pERK signal measured in (b) for DMSO (black, n=26) and DEL-22379 (green, n=26), plotted as scatter plot of embryos and mean±s.e.m. p=0.0119. **(i)** A-P somite sizes following 13 somites stage embryos treated with DMSO (black, n=15) or BI-D1870 (25 µM, 15 min, purple, n=15). p=0.0014 for 17^th^ and <0.0001 for 18^th^ somite comparison, >0.05 for the rest. Spatial profiles are presented as mean±s.e.m. Box and whisker plots are 10^th^ – 90^th^ percentile with outliers as dots. Posterior is left.

We then treated 14 somite-stage embryos with DEL-22379 for 35 min and measured forming somite sizes until 21 somite-stage (**Figure 4f**). Cells commit into forming somite boundary in the mid-PSM, at the determination front, and execute full segmentation process over a course of ∼1.5-hour period (corresponding to 3-4 clock cycles) [15]. This results in three predetermined somites in the anterior PSM (somites #15, 16, and 17), sheltered from signal perturbations [15, 47, 48]. As such, inhibition of ERK dimerization with DEL-22379 increased the size of drug-targeted somites (#18 and 19) despite no reduction of pERK levels, rather facilitation of its nuclear localization (**Figure 4c**); a phenotypic outcome long thought to require lower ERK activity (**Figure 4f,g**). We had earlier proposed cells commit into segmentation by comparing their ERK activity with that of neighbours, at a critical 22% difference, *i.e.,* spatial fold-change (SFC) [15]. When we computed the critical SFC position –the determination front–from the measured pERK gradient in **Figure 4b**, we observed a posterior shift from 175.4±3.3 (DMSO) to 165.5±1.8 µm (DEL-22379, mean±s.e.m., **Figure 4h**) as cells in DEL-22379 treated embryos reached a steep signal gradient (**Figure 4a**) mildly sooner (posterior) than the control embryo cells. This 9.9 µm posterior shift in SFC can explain determination of a larger somite upon ERK dimerization inhibition.

### Strong RSK negative feedback is essential for segmentation and axis elongation

We next revisited RSK inhibition which had resulted in a sudden drastic (∼5-fold) increase in ERK activity, as well as a more prominent nuclear localization upon treatment, indicating a strong NF arm in the pathway. Asking how weakening that strong NF arm would impact the segmentation phenotype, we treated 13-somite stage embryos with 25 µM BI-D 1870 for 15 min and observed somite segmentation in live embryos within the next 2 hours (**Figure 4i, Figure S2**). We observed an immediate reduction in the size of the somite being determined during drug treatment (#17), compared to DMSO treated control embryos (**Figure 4i, Figure S2**). We verified that embryos segmented the same number of somites and showed axis elongation in drug-treated vs. control groups over the course of 2 hours post-treatment (**Figure S2**). Interestingly, a mere 5 min longer treatment resulted in full abruption of segmentation process beyond the predetermined three somites and resulted in a shortened axis. Measured axis length in two-hours post-treatment was comparable with the PSM size of 13 somite stage embryos (the beginning of the treatment), indicating a near arrest of axis elongation upon 20 min drug treatment (**Figure S2**). These results indicate sudden increase of pERK activity upon pRSK inhibition can result in determination of a smaller somite, followed by a recompensing large somite after drug removal. The axis elongation and somitogenesis system further functions near catastrophe with weakened pRSK.

## DISCUSSION

Cells can carry out complicated computations with network wiring and feedback loops of signal transduction pathways. Here, we studied multi-tier architecture of FGF-ERK pathway within the context of somite segmentation in vertebrate embryos. Our results indicate that FGF-ERK axis is prone to oscillatory dynamics, and the RSK node, as a strong NF arm, keeps this tendency suppressed. Relaxing either ERK or RSK nodes of the pathway with specific inhibitors result in emergence of tissue-wide oscillations along the PSM. The segmentation clock’s post-translational coupling to ERK to drive the oscillatory pERK gradient and somite segmentation appears to exploit this intrinsic oscillatory tendency of ERK activation. As the upstream activator of RSK, the ERK node is ideally suited to couple an extrinsic oscillator. Periodically inhibiting ERK activity will directly reduce RSK activation and initiate a delayed rebound in the cascade, effectively forcing the system into oscillations by triggering full-loop excursions.

Our results revealed pRSK as a key actor in segmental commitment and axis elongation. Notably, pERK activity increased ∼5-fold upon pRSK inhibition (**Figure 2b**) revealing RSK as a strong repressive arm feeding back to the network and highlighting dynamic signal sampling capacity of pERK. This capacity aligns with models proposing ERK to rely on zero-order ultrasensitivity for signal amplification [49, 50]. Inhibition of pRSK for 20 min also arrested somite determination as well as axis elongation. Brief and mild RSK inhibition (15 min, 25 µM) reduced the segmental commitment size in corresponding somite and and an increase in the following. This can be explained by a sudden freeze of determination front upon pRSK inhibition which was relaxed upon drug washout like a spring-mass system. In parallel, further arrest of segmental commitment in 20 min treatment can be explained by clock’s lack of capacity to drive oscillations any further with increasing pERK signal. Axis elongation is also controlled downstream of FGF signaling [51–54] and is linked to the pAKT branch of the pathway [55]. Arrest of axis elongation despite drastically high pERK activity can be due to toggle switch like cross-regulation between pERK and pAKT branches [56]. Lastly, both upstream receptor inhibition and more direct ATP-competitive ERK-inhibitors resulted in strong reduction in pRSK activity gradient. However, RSK maintained a baseline level of activity throughout the PSM, indicating a maintained pERK independent pool. This pool appears to fully eliminate pERK beyond the mid-PSM until FGF/ERK signal turns back on in a restricted and polarized fashion in forming somites [57, 58].

Notably, when RSK activity is inhibited, pERK activity expands in the neural tube and emerges in the notochord until a slow acting, potentially transcriptional feedback, mechanism wipes it out by 50 minutes of treatment. For the neural tube, sustained or ectopic activation of FGF/ERK signal has been shown to result in tumorigenesis and neoplasia in the developing chicken spinal cord [59]. For the notochord, a recent work highlighted unchecked activation of FGF signalling in embryonic stem cells promotes endoderm and lateral mesoderm in the expense of notochord [60]. Moreover, dynamic ERK activity has also been indicated in the notochord sheath segmentation later in development [61]. Altogether, pRSK feedback node can be essential to prevent precocious or ectopic activation of pERK in those tissues which appear to be detrimental for proper development.

ERK dimerization is known to be required for cytoplasmic retention of active (phosphorylated) ERK. Supportingly, we observed DEL-22379 inhibition of ERK dimerization increased nuclear localization of pERK without significantly changing the pERK gradient peak or the expression of transcriptional target, *dusp6*. Notably, the treatment increased somite size in alignment with the spatial fold-change detection of the ERK gradient. Those intriguing results indicate segmental commitment likely relies on a yet-to-be discovered post-translational activity [62] of pERK mainly in the cytoplasm rather than a transcriptional regulation. Supportingly, although tens of genes, *e.g.*, Mesp transcription factors [62–64], protocadherins [65], Ephrin ligand and receptors [66, 67] are turned on for the segmentation process in the anterior PSM [48], none of those transcriptional responses coincide with initial segmental commitment in mid-PSM [20].

The ERK pathway has been implicated in numerous diseases including congenital RASopathies and beyond [68, 69]. At least 40% of cancers are linked to aberrant ERK activation [70–72]. Recent studies imply dynamics of ERK activation, rather than mere levels, being instructive for key developmental processes including germ layer commitment in *Drosophila* [73, 74], osteogenesis in fish scales [75, 76], embryonic vs. extraembryonic fate of mammalian inner cell mass [77], lymphatic valve formation [78], angiogenesis [79], and somitogenesis [18, 19]. Further studies may investigate conserved features of ERK feedback dynamics across species. Recent development of precise tools for biosensors [19, 80–82], spatial manipulation [83–85], pharmacological inhibition and simultaneous high-resolution imaging [86] of kinase signaling in living embryos or gastruloids [87–89] can facilitate better understanding of pattern-informative signal dynamics. For pharmacological perturbations, longitudinal imaging should be supported with controlled immunostaining data as many kinase reporters rely on molecular interaction with active ERK. Understanding ERK feedback dynamics will be essential to reveal how cellular decision-making happens during development and disease.

## ACKNOWLEDGEMENTS

We thank Ashley Libby, Jonathan Dushoff, and Ertuğrul M. Özbudak for providing critical feedback on the manuscript. We acknowledge Alina Altinbayeva for initial discussions and contributions to data collection in Figure 4a,b,f, and g; and other members of Simsek Lab for valuable feedback. We thank members of Wilson, Little, and Simsek Labs for zebrafish husbandry and fish system maintenance, and McMaster Department of Veterinary Service and Compliance (VSC) for veterinary oversight. This research was supported by National Science and Engineering Research Council of Canada (NSERC) Discovery Grant (RGPIN-2024-06200), and Canadian Foundation for Innovation (CFI) John R. Evans Leaders Fund (44834) awarded to M.F.S.

## AUTHOR CONTRIBUTIONS

**Conceptualization:** M.F.S., **Research Design and Methodology:** M.F.S., H.R., **Data Acquisition:** H.R., R.B., B.B., M.F.S., **Data Analysis:** M.F.S., H.R., R.B., B.B., **Supervision:** M.F.S., **Writing – Initial Draft:** M.F.S., H.R., R.B., **Writing – Final Draft:** M.F.S., H.R., R.B., B.B., **Funding Acquisition:** M.F.S.

## DATA AVAILABILITY

Microscopy data analyzed in the paper will be made available at BioStudies before publication. Simulation and image analysis codes are available at GitHub: https://github.com/mfsimsek/ERKFeedbackManuscript.

## Supplementary Figures

**Supplementary Figure S1.**
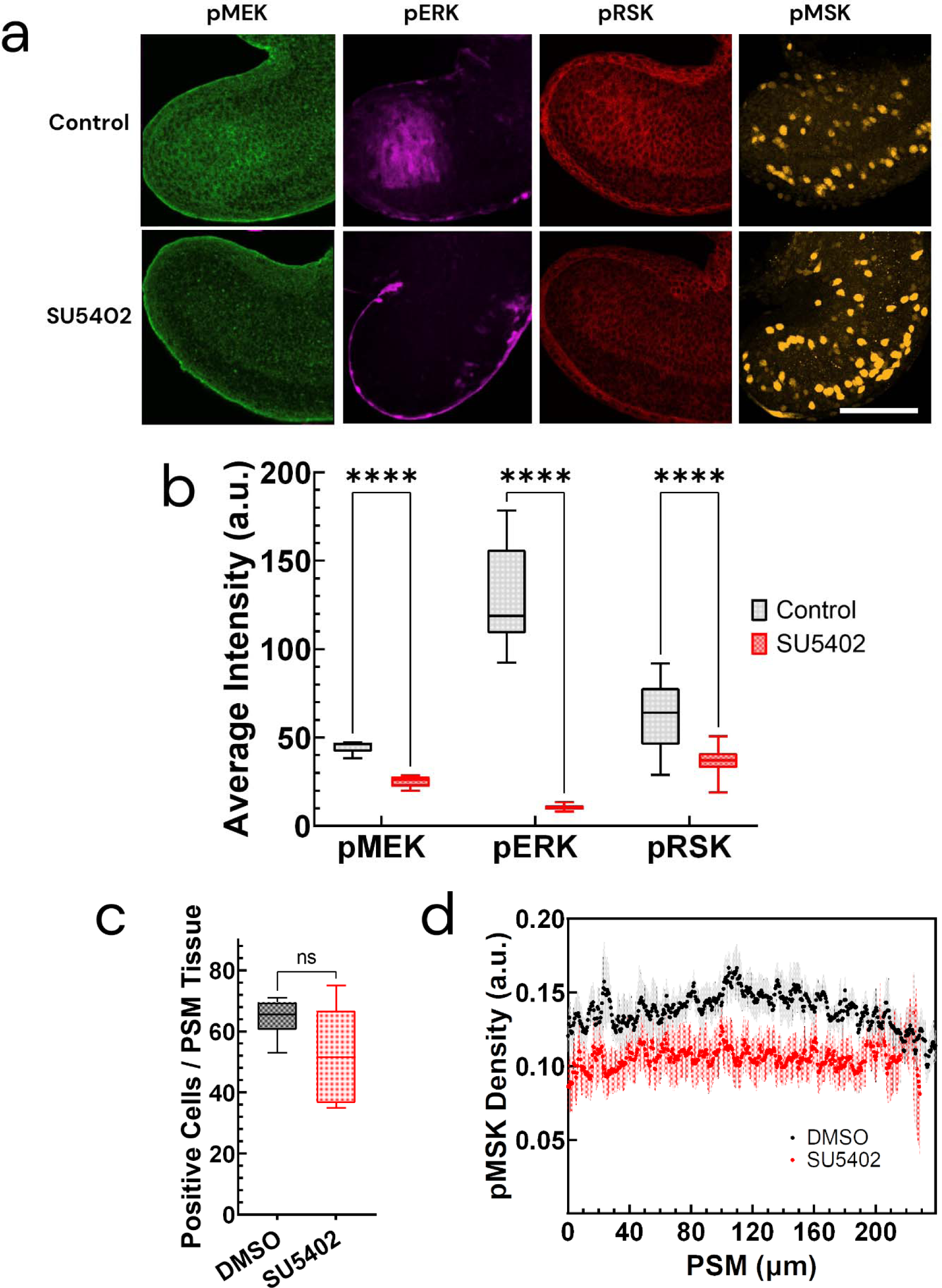
**(a)** Representative pMEK (green), pERK (magenta), pRSK (red), and pMSK (orange) immunostaining images of 18 somite stage zebrafish embryo tails fixed following control (top) vs. SU5402 (50 µM, 45 min, bottom) treatment. **(b)** Peak intensities of pMEK, pERK, and pRSK for DMSO (black, n=5, 7, and 23 resp.) vs. SU5402 FGFR inhibition (red, n=5, 6, and 32 resp.) experiments. p<0.0001 for all comparisons. **(c)** Total number of pMSK positive cells within the PSM for DMSO (black, n=6) vs. SU5402 (red, n=8) treated embryos. **(d)** Spatial profile of pMSK levels along the PSM for DMSO (black, n=6) and SU5402 (red, n=8) treatment groups, after masking out the signal from overly expressing individual cells (p=0.08). Spatial profiles are presented as mean±s.e.m. Box and whisker plots are 10^th^ – 90^th^ percentile with outliers as dots. Microscopy images are lateral view. Posterior is left. Scale bar is 100 µm.

**Supplementary Figure S2.**
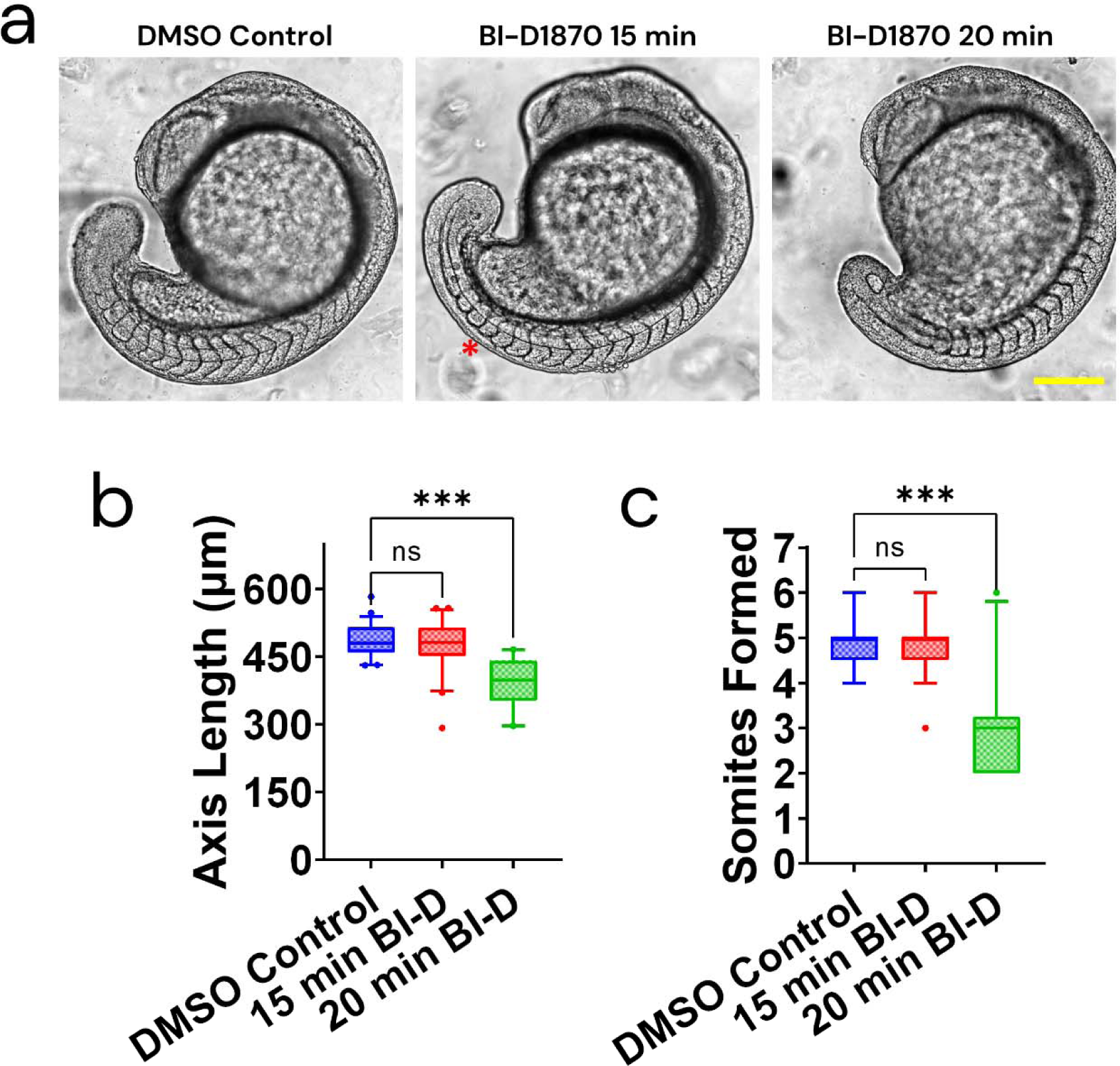
**(a)** Sample brightfield images of 18 somite stage zebrafish embryos observed for somite sizes following DMSO (left) or BI-D1870 (25 µM, 15 min, middle, 20 min, right) treatments at 13 somite stage. Somite with shorter size in 15 minutes treatment is highlighted with red asterisk. Yellow scale bar is 200 µm. **(b)** Axis length measured from the posterior border of 13^th^ somite marking the beginning of the treatment for DMSO (blue, n=25), and 15 min (red, n=21), or 20 min (green, n=10) drug treatment groups. p>0.9999 for DMSO vs. 15 min, and p=0.0004 for DMSO vs. 20 min. **(c)** Number of somites formed after 13^th^ somite within 2 h 45 min window following same treatments. p>0.9999 for DMSO vs. 15 min, and p=0.0002 for DMSO vs. 20 min.

## Methods

### Animals

All animal protocols were approved by the Animal Research Ethics Board of McMaster University (AUP-23-51) and are performed in accordance with the Canadian Council on Animal Care guidelines. Zebrafish were housed under 14:10h light–dark cycle and were fed dry food and brine shrimp twice a day. Water quality parameters were maintained automatically with a YSI-controller and recorded daily. Embryos from wild-type or Tg(*hsp70l*:*HA-her1*) [47] zebrafish were used for the experiments.

Tg(*hsp70l:HA-her1*) fish (zf52Tg in zebrafish information network ZFIN [90]) were kindly gifted by Özbudak Lab. Embryos were collected in breeding tanks or egg collection baskets within the vivarium tanks. Collected embryos were raised in 28.5°C until the 50% epiboly stage, after which they were raised in 23°C overnight until the desired developmental stage for experiments. Embryos were manually dechorionated using needle tips and dissections of embryo tailbuds were performed on fixed embryos with microsurgical knife and lash tool.

### Heatshock experiments

Homozygous Tg(*hsp70l*:*HA-her1*) embryos were placed in a 30mL, 38.5°C pre-warmed bath of system water after manual dechorionation. Embryos were heat shocked according to their duration (10, 20, 30, 45, 60 minute) such that at the end of their heat shock, all embryos were matched to 16 somites stage. A wild-type batch was also heat-shocked for the longest duration (60 minutes) to control for plausible heatshock response artifacts. A batch of transgenic embryos which didn’t go through heatshock procedure was also fixed to serve as negative control for possible leaky promoter expression. All treatment and control groups were immediately fixed after heat shock using 4% paraformaldehyde (PFA) in phosphate buffer saline (PBS), and left overnight in 4°C.

### Pharmacological Treatments

Embryos at proper somite stage were dechorionated prior to treatment. Embryos were treated with 50 μM SU5402 (TOCRIS #3300/1), 20 μM VX-11e (Cayman #19932), 25 or 50 μM BI-D1870 (Cayman #33557), 20 μM DEL-22379 (Cayman #22433) all diluted in fish system water. Embryos were treated with the drugs at 23°C in dark conditions for various durations depending on the experiment. All control embryos were incubated in system water containing DMSO, diluted to match the concentration used in drug-treated conditions. Following treatment, embryos were immediately fixed for fluorescent immunohistochemistry or fluorescent *in situ* hybridization or observed to grow and make somites to quantify segmentation and axis elongation.

### Fluorescent immunohistochemistry

For immunostaining experiments, whole embryos were fixed in 4% PFA at room temperature for 2h or overnight in 4°C, upon reaching the correct somite stage or following drug treatments. Fixed embryos were washed in 0.1% Tween20 in PBS (PBST) and dechorionated. Gradual dehydration was performed into MeOH and embryos were then stored at −20°C. Following gradual rehydration, embryos were permeabilized in 2% Triton X-100 in PBS (PBSTx) for 1h at room temperature. Samples were blocked for 2h at room temperature using serum diluted in the appropriate buffer as detailed below. The following primary antibodies were used for immunofluorescence staining: rabbit monoclonal anti-p-ERK1/2 (T202/Y204) (4370, 1:1000, CST), rabbit monoclonal anti-p-MEK1/2 (S217/221) (9154, 1:400, CST), rabbit monoclonal anti p-p90RSK (Ser380) (11989, 1:500, CST), and rabbit monoclonal anti-p-MSK1 (Thr581) (9595, 1:500, CST), rabbit monoclonal anti-HA-tag (3724, 1:400, CST). Primary antibodies were diluted in the blocking solution and incubated overnight at 4°C. Embryos were washed with respective buffers to remove residual antibody. Embryos were then incubated with secondary antibody and counterstain, diluted in buffer for 2h at room temperature. An Alexa Fluor 647 goat anti-rabbit IgG (H+L) (4414, 1:400 for anti-p-MEK, 1:200 for the rest) or Alexa Fluor 488 goat anti-rabbit IgG (H+L) (4412, 1:200, CST) secondary antibody was used. A 1:1000 dilution of SYTOX™ Green or TO-PRO-3 Iodide (S33025, Invitrogen) or 1:50,000 dilution of Nuclear Green™ DCS1 (17550, AAT Bioquest) was used as cell nuclei counterstain.

For immunostaining of HA-tagged proteins, 0.1% PBSTx was used for washes, and a serum cocktail (2% normal sheep serum (NSS), 2% bovine serum albumin (BSA), and 0.5% goat serum (GS)) in 0.1% PBSTx was used for serum blocking and the antibody solution. Prior to the secondary antibody stain, the anti HA-tag group had an additional 1-hour permeabilization with 2% PBSTx at room temperature. For immunostaining of pERK, MAB-D-Tx (1% DMSO, 0.1% Triton X-100) was used for washes, and a serum cocktail (2% fetal bovine serum (FBS), 1% GS) in MAB-D-Tx was used for serum blocking and antibody solution. For immunostaining of pMEK, MAB-D-Tx (1% DMSO, 0.1% Triton-X 100) was used for washes, and a serum cocktail (2% NSS, 0.5% GS) in MAB-D-Tx was used for serum blocking and antibody solution. For immunostaining of pRSK, 0.1% PBSTx was used for washes, and a serum cocktail (5% FBS, 2% GS) in PBSTx was used for serum blocking and antibody solution. For immunostaining of pMSK, MAB-D-Tx was used for washes, and a serum cocktail (2% NSS, 2% BSA) in MAB-D-Tx was used for serum blocking and antibody solution.

### Fluorescent *in situ* hybridization

An RNA probe plasmid generated for zebrafish *dusp6* gene was linearized with NotI, purified, and *in vitro* transcribed to generate digoxigenin (DIG)-labeled RNA probe. For *in vitro* transcription, DIG labeling mix was prepared by combining ATP (50 mM), GTP (50 mM), CTP (50 mM), UTP (50 mM), DIG-11-UTP (3.5 mM), and nuclease-free water. RNase inhibitor was included to enhance RNA stability, and dithiothreitol (DTT; 100 mM stock) was added to a final concentration of 5 mM alongside the template linearized DNA and the NTP mix. The T7 RNA polymerase (NEB #M0251S) was added last to the 30 μL reaction mix on ice and the prep was incubated in a water bath at 37°C for 2.5 hours to allow transcription. Following transcription, DNase (1 μL) was added to each reaction, and samples were incubated for an additional 15 min at 37°C to degrade the DNA template prior to RNA precipitation with lithium chloride and ethanol.

We performed standard *in situ* hybridization protocols used earlier [48] including fixation, dehydration and rehydration steps followed by incubation with prehybridization mix at 61°C for 2-3 hours, and the RNA probe mix overnight. On the second day, we passaged embryos through SSC wash buffer serial dilutions at 61°C, finally going into the serum block solution MAB-Tw-B-N (2% BSA, 5% NSS, 0.1% Tween-20 in MAB buffer) for 2 hours at room temperature and Anti-DIG-POD (Roche, #11207733910), diluted in MAB-Tw-B-N (1:1000) for O/N at 4°C with rotation (∼60 rpm). Next day, embryos were washed three times in PBS-Tw at room temperature and embryo tails were dissected using a microsurgical knife, ensuring that the yolk granules were not dispersed. Tyramide signal amplification was performed using a freshly prepared reaction buffer (819 μL nuclease-free water, 100 μL borate buffer (1 M stock, pH 8.5; 100 mM working concentration), 80 μL dextran sulfate (50% w/v), 1 μL Tween-20, and 0.1 μL 30% H_2_O_2_. TO-PRO-3 nuclear stain (Invitrogen #S33025; 1:1000), and AF-488 tyramide (Lumiprobe #3805; 1:250) were added to the reaction buffer. Embryos were then incubated in the reaction buffer for 30 min without rotation to allow signal development. Signal intensity was assessed using a confocal microscope. Following incubation, embryos were washed out four times in PBS-Tw.

### Microscopy

Fluorescent *in situ* hybridization or immunohistochemistry samples were flat (for earlier) or laterally (for later stages) mounted in glycerol on glass slides. Imaging was performed using the Leica TCS SP5 Laser Scanning Confocal Microscope. A 63x NA 1.20 WI objective was used to image PSM tissues at 2 μm interval z-slices for a total of 11 slices depth.

Brightfield imaging of somites was performed using an Olympus BX60 fluorescence microscope with 5x objective. HCImage software was used to capture images on a Hamamatsu 1394 ORCA-ERA camera.

### Image Quantification

Image analysis was performed using Fiji (ImageJ) [91]. We used an in-house built user-in-the-loop macro enabling circular region of interest (ROI) averages as well as cell-to-cell variability or line of interest (LOI) spatial profiles on nuclear or cytoplasmic masked or unmasked fluorescence signal channels of interest, along the mounted tissue (provided in GitHub). Briefly, nuclear mask is created from nuclear counterstain channel following sliding paraboloid background subtraction, local contrast enhancement, and local thresholding algorithms. To minimize border artifacts, created mask is eroded once. A cytoplasmic mask is defined by dilating the nuclear mask twice, and subtracting the original mask from the dilation result, resulting in a crest surrounding nuclear signal pixels. Nuclear and cytoplasmic masked as well as unmasked images are then generated for each channel of interest.

For ROI quantification of mean signal intensity, a maximum intensity projection of 3-stacks corresponding to mid-PSM tissue was used. For gradient quantification, segmented LOI (60 μm width) was drawn from the tailbud to the anterior PSM following the medial plane curvature of the tissue. The “Plot Profile” function was used to quantify the signal intensity of the LOI for all samples, which was then averaged to determine the graded distribution of protein activity along the PSM.

The determination front position is calculated from the baseline removed pERK signal by computing spatial fold change (SFC) of pERK along the PSM in GraphPad Prism. For SFC, using 6.2 µm neighbour distance between cells [15], we divided the average pERK immunostaining for ±3.1 µm surrounding a specific location by the average signal from 3.1 µm – 9.3 µm anterior location and subtracted one. We then smoothed (zeroth order, for 25 microns) the SFC plot from tail bud until the position it starts asymptotically increasing (down the gradient as pERK approaches to zero), and recorded position values along the PSM corresponding to critical 0.22 SFC value marking the determination front [15].

Somite sizes from brightfield images were measured using the line tool in between midpoints of intersomitic furrows as the somites were formed. Axis length was measured using segmented line tool following the tissue curvature until tail bud.

### Statistical Analysis

All graphing and statistical analysis was performed using GraphPad Prism software. We first performed normality test on a given dataset. If distributions failed the Shapiro–Wilk normality test, we used Mann–Whitney nonparametric rank comparison test for two datasets, and Kruskal–Wallis nonparametric test with the relevant multiple-comparison corrections for three or more datasets. For data passing the normality test, we performed parametric Student’s t-test (two-tailed, without equal standard error assumptions with Welch’s method). Sample-size-relevant corrections were used for multiple comparisons. 2-4 independent repeats were performed for experiments, and n values indicate the total number of independent samples. Fish embryos from at least three natural spawnings were mixed for each experiment.

### Simulations

Focusing on single cell level, we developed a delayed differential equation reaction simulation where an activator (*A*(*t*)) phosphorylates MEK. Phosphorylated MEK (*M*(*t*)) phosphorylates ERK. Phosphorylated ERK (*P*(*t*)) then phosphorylates RSK. Upon phosphorylation, RSK (*R*(*t*)) feeds back onto upstream activator with time delay *τ_R_* and *P*(*t*)) feeds back onto MEK with time delay *τ_P_*.

The system of delay differential equations is defined as:

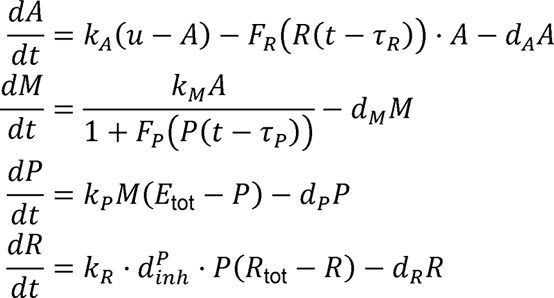

where,

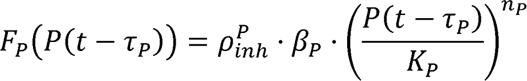

is feedback term from pERK onto MEK activation, and

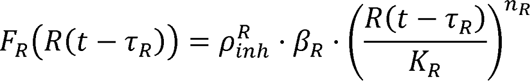

is feedback term from pRSK onto upstream activator A. Fixed parameter values and descriptions used are listed as **Supplementary Table S1**.

We then performed a grid search across five free parameters as follows:

1. Input stimulus level (*u*): *u* ∈ {0.25,, 0.5,, 1.0,, 2.0 4.0 8.0 16.0}
2. pRSK feedback strength (*β_R_*): *β_R_* ∈ {2.0,, 4.0,, 8.0,, 16.0 32.0 64.0 128.0}
3. pERK feedback strength (*β_P_*): *β_P_* = α*β_R_*, *w*ℎ*ere α* ∈ {0.125,, 0.25,, 0.5,, 1.0 2.0 4.0 8.0}
4. pERK feedback delay (*τ_P_*, *min*): *τ_P_* ∈ {2.0,, 3.0,, 5.0, 8.0 13.0 21.0}
5. pRSK feedback delay (*τ_R_*, *min*): *τ_R_* ∈ {10.0,, 15.0,, 20.0, 25.0 35.0 50.0}.

The simulation integrated the delayed differential equation system over a total duration of *T* = 1200.0 *min* with a fixed time step *dt* = 0.02 *min* using forward Euler scheme. Constant initial histories prior to *t* = 0 are initialized around a base state [*A*, *M*, *P*, *R*] = [0.5, 0.5, 2.0, 3.0].

For each parameter combination in the grid search, the system is simulated across three conditions: baseline, i.e., no drug perturbation 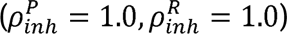, pERK drug inhibition 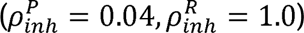, and pRSK drug inhibition 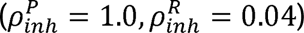. A parameter combination is classified as a valid candidate for experimentally observed dynamics if the baseline state reaches a stable steady state while both feedback-inhibited conditions produce sustained oscillations. We evaluated this by computing the peak-to-peak amplitude (over the final 20% of the simulation window, *t* = 960 − 1200 *min*) across *M*, *P*, and *R*. Stability in the baseline required all computed amplitudes to fall below 10^−3^, whereas each inhibited condition must produce oscillations exceeding an amplitude threshold of 0.05 in at least one pathway variable. When a candidate meets these criteria, we recorded the parameters, computed amplitudes, and plotted the signal dynamics over the final 400 *min*. Simulations were run on MATLAB R2023b on a Windows computer with i7-13700T (1.40 GHz) processor.

**Supplementary Table S1.** Fixed simulation parameters.

| **Symbol** | **Description** | **Value** |
|---|---|---|
| **Activator (***A***) dynamics** |  |  |
| *k<sub>A</sub>* | Activation rate constant of *A* | 0.20 *s*<sup>−1</sup>(*first order*) |
| *d<sub>A</sub>* | Basal degradation / inactivation rate constant of *A* | 0.02 *s*<sup>−1</sup>(*first order*) |
| **MEK (***M***) dynamics** |  |  |
| *k<sub>M</sub>* | Activation rate constant by A | 1.00 *s*<sup>−1</sup>(*first order*) |
| *d<sub>M</sub>* | Dephosphorylation / degradation rate constant of *M* | 0.20 *s*<sup>−1</sup>(*first order*) |
| **ERK (***P***) dynamics** |  |  |
| *k<sub>P</sub>* | Phosphorylation rate constant by *M* | 0.50 *s*<sup>−1</sup>(*second order*) |
| *d<sub>P</sub>* | Dephosphorylation / degradation rate constant *P* | 0.50 *s*<sup>−1</sup>(*first order*) |
| *E*<sub>tot</sub> | Total pool concentration of ERK | 10.0 |
| **RSK (***R***) dynamics** |  |  |
| *k<sub>R</sub>* | Phosphorylation rate constant by *P* | 0.20 *s*<sup>−1</sup>(*second order*) |
| *d<sub>R</sub>* | Dephosphorylation / degradation rate constant or *R* | 0.10 *s*<sup>−1</sup>(*first order*) |
| *R*<sub>tot</sub> | Total pool concentration of RSK | 10.0 |
| **Hill function parameters** |  |  |
| *K<sub>P</sub>* | Threshold / half-maximal constant for pERK feedback | 4.0 |
| *K<sub>R</sub>* | Threshold / half-maximal constant for pRSK feedback | 5.0 |
| *n<sub>P</sub>* | Hill coefficient for pERK feedback | 2.0 |
| *n<sub>R</sub>* | Hill coefficient for pRSK feedback | 2.0 |
| **Drug treatment parameters** |  |  |
| *ρ<sub>inh</sub><sup>P</sup>* | Drug inhibition of pERK | ∈ {1.0, 0.04} |
| *ρ<sub>inh</sub><sup>R</sup>* | Drug inhibition of pRSK | ∈ {1.0, 0.04} |

## Supplementary Methods

The protocol for doubly phosphorylated ERK (pERK) has been established in zebrafish PSM [15, 19]. However, many other proteins within the transduction pathway lacked optimized protocols. We first optimized IHC protocols for pMEK, pRSK, and pMSK as upstream and downstream interactome for pERK (**Figure S1**). The IHC located the pMEK and pRSK primarily in the cytoplasm and pMSK within the nucleus while pERK was distributed to both the cytoplasm and the nucleus, consistent with previous *in vitro* findings [32, 92]. Although both pMEK and pRSK exhibited clear postero-anterior gradients in the PSM, similar to pERK, MSK-active cells were observed in a salt-and-pepper distribution within the tailbud, showing no clear spatial correlation with ERK activity gradient. This lack of correlation may be explained by the fact that MSK can be activated by other MAPKs, including p38/SAPK [93]. While ERK-mediated activation of MSK typically occurs in response to mitogenic signals, p38-mediated activation is primarily associated with cellular stress responses.

We next verified specificity of IHC by performing a transient deactivation of pathway through strong SU5402 drug treatment. SU5402 is an inhibitor of FGFR1 [94], the primary activator of ERK signal in the posterior PSM. Similar to pERK, pMEK and pRSK displayed gradients in DMSO-control embryos with peak activity before the mid-PSM and a gradual decline toward the aPSM (**Figure S1**). Following SU5402 treatment, all three gradients were lost, confirming that the IHC protocols for pMEK, pERK, and pRSK proteins provide a reliable quantification of protein activity. Notably, pRSK had a considerably high baseline levels which persisted following FGFR inhibition, indicating pERK independent maintenance of certain RSK pool in phosphorylated state. On the other hand, the IHC for pMSK revealed no significant difference in the number of pMSK-positive cells compared to control embryos (**Figure S1**). Since SU5402 effectively abolishes ERK activity, the persistence of pMSK suggests that MSK activation in the PSM is primarily mediated by the p38 pathway rather than ERK. We also observed a weak graded pMSK signal along the PSM cells which are not strongly phosphorylating MSK (**Figure S1**). This weak gradient disappeared upon SU5402 treatment, pointing to a small contribution of pERK on MSK activity as well.

