## Supplementary figures and images for "Two-Node Negative Feedback of ERK Signaling Facilitates Oscillatory Coding for Vertebrate Embryo Segmentation"

### Figure S1

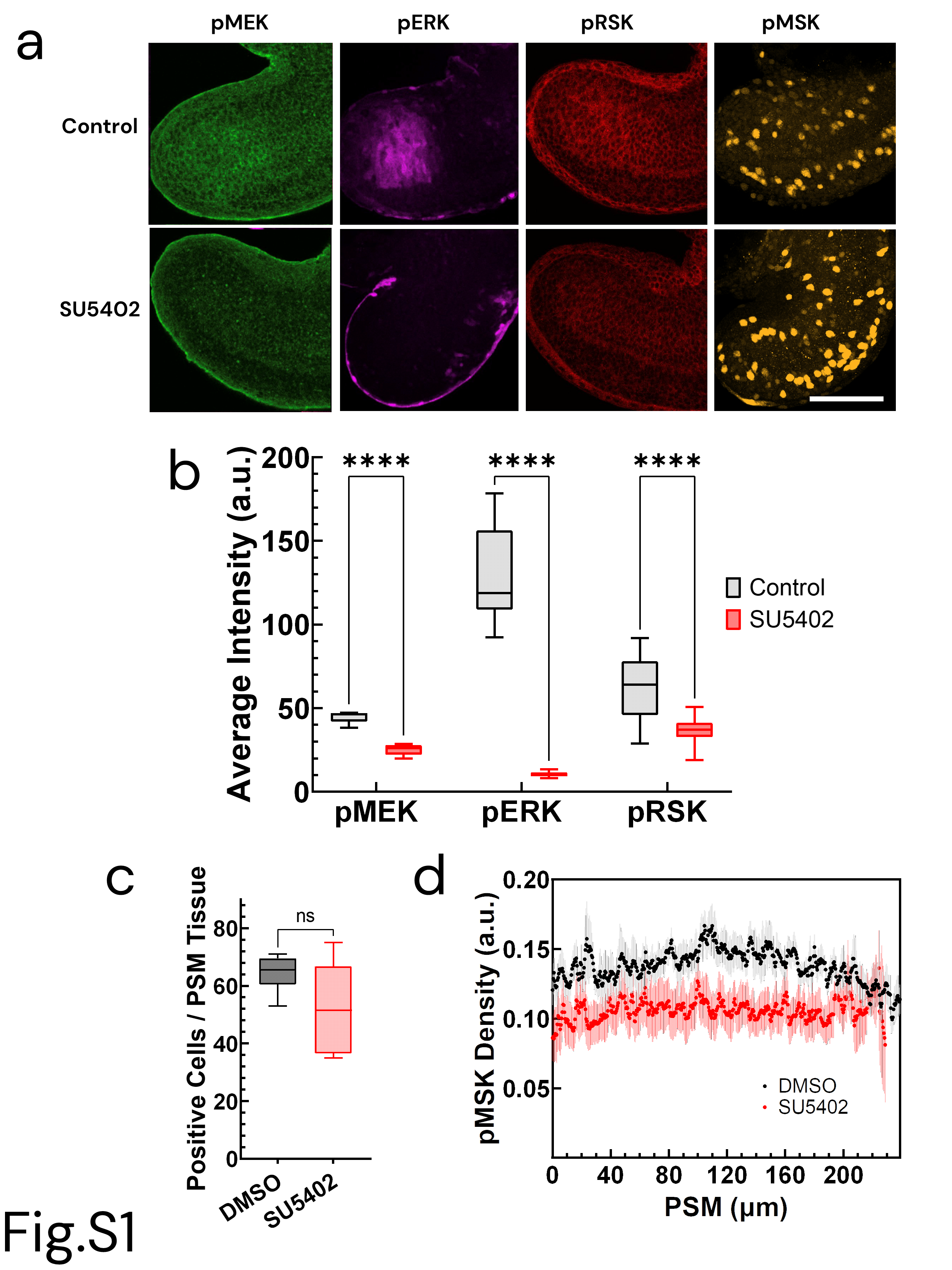

### Figure S2

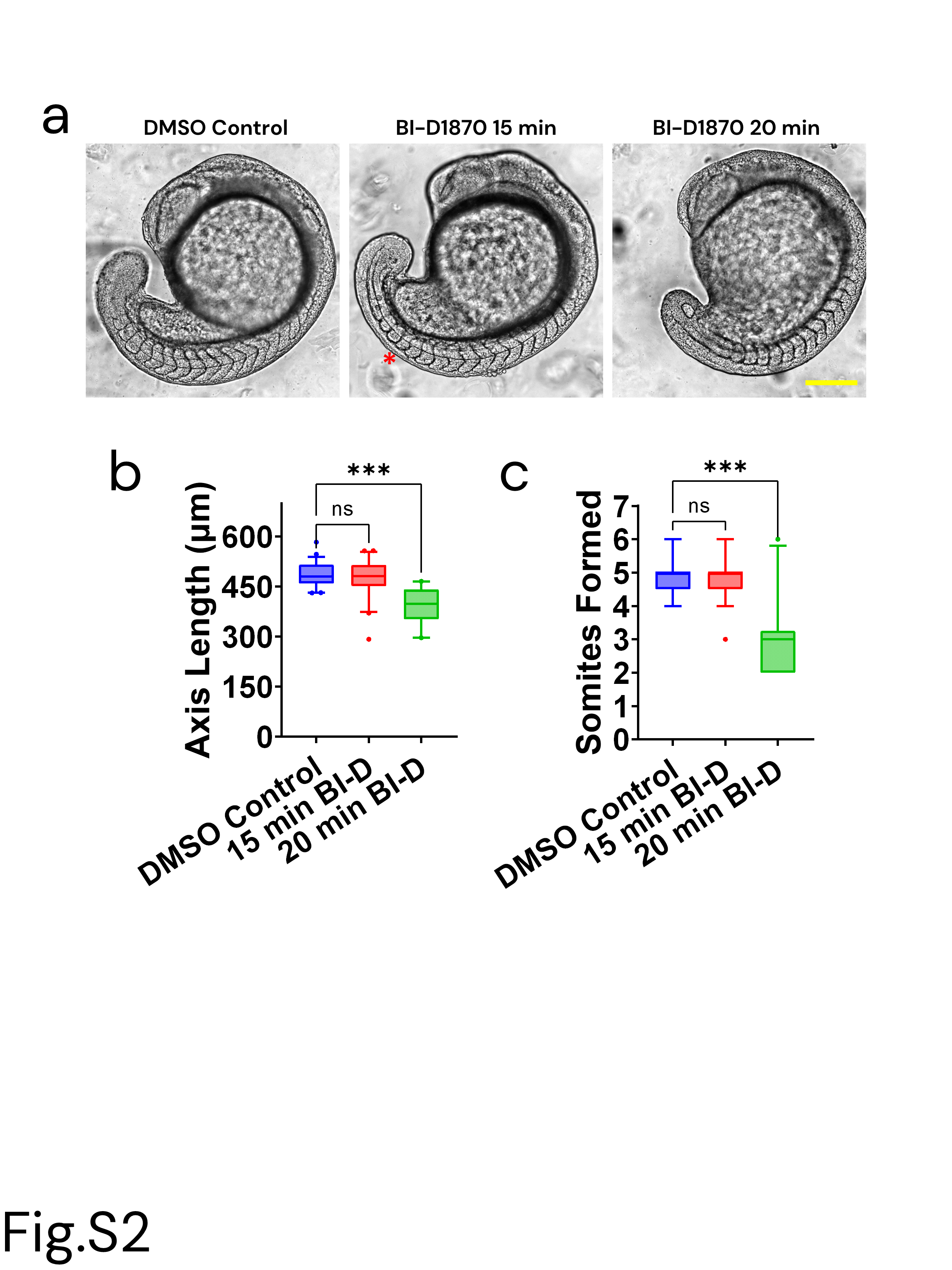
